# Expression, purification, and structural characterization of *Chelonia mydas* G6PC3

**DOI:** 10.64898/2026.12.18.775095

**Authors:** Geshu Zhang, Wanqin Zhang, Hongli Hu, Xue Guo

## Abstract

Glucose-6-phosphatase catalytic subunit 3 (G6PC3), also known as G6Pase-β, is an endoplasmic reticulum (ER) membrane phosphatase that plays a crucial role in neutrophil function and survival. Together with the glucose-6-phosphate transporter (G6PT), G6PC3 removes 1,5-anhydroglucitol-6-phosphate, a metabolite that inhibits hexokinases and impairs glycolysis when it builds up. Loss-of-function variants in the human G6PC3 gene cause severe congenital neutropenia type 4. Structural studies of G6PC3 require the production of purified, homogeneous protein suitable for cryo-electron microscopy (cryo-EM). Here, we screened G6PC3 orthologs by transient transfection and identified the green sea turtle (*Chelonia mydas*) G6PC3 ortholog (ChmG6PC3) as a promising candidate based on its expression level and size-exclusion chromatography (SEC) profile. We then expressed ChmG6PC3 in HEK293S GnTI⁻ cells using the pEG-BacMam system and purified it in lauryl maltose neopentyl glycol and cholesteryl hemisuccinate. SEC analysis and cryo-EM two-dimensional (2D) classification revealed particles assembled in dimers. To provide an additional feature for particle analysis, we fused an ALFA tag to the C terminus of ChmG6PC3. Cryo-EM 2D classification of the tagged protein in the presence of an anti-ALFA nanobody showed features consistent with nanobody binding. This workflow provides a starting point for further optimization and structural characterization of G6PC3 by cryo-EM.

## 1. Introduction

The glucose-6-phosphatase (G6Pase) system plays a central role in glucose metabolism by hydrolyzing glucose-6-phosphate (G6P) to glucose and inorganic phosphate[1, 2]. In gluconeogenic tissues, this reaction constitutes the final step of both gluconeogenesis and glycogenolysis, enabling the release of glucose into the circulation during fasting[1, 3]. The system operates across the endoplasmic reticulum (ER) membrane: the glucose-6-phosphate transporter (G6PT, encoded by SLC37A4) transports G6P into the ER lumen, where it is hydrolyzed by a G6Pase catalytic subunit[2, 4–6].

The mammalian G6Pase catalytic-subunit family comprises G6PC1, G6PC2, and G6PC3, which exhibit different tissue distribution and physiological function[7]. G6PC1, also known as G6Pase-α, is expressed predominantly in the liver, kidney, and small intestine and is essential for systemic glucose production and blood glucose homeostasis[2, 8]. G6PC2 is enriched in pancreatic β-cells, where it modulates glucose metabolism and glucose-stimulated insulin secretion[9–11]. In contrast, G6PC3, also known as G6Pase-β, is ubiquitously expressed and has a physiological role distinct from that of G6PC1[2, 12, 13].

The importance of G6PC3 is particularly evident in neutrophils. Pathogenic variants in G6PC3 cause severe congenital neutropenia type 4 (SCN4), which is characterized by reduced neutrophil numbers, impaired neutrophil function, and susceptibility to infection; some affected individuals also exhibit developmental abnormalities[14–17]. Similarly, G6PC3-deficient mice develop neutropenia and show impaired neutrophil activity and increased susceptibility to bacterial infection[18]. Mature neutrophils rely heavily on glycolysis for energy production, making their survival and antimicrobial functions particularly sensitive to disturbances in glucose metabolism[19, 20].

An important advance in understanding G6PC3 function came from the identification of its role in metabolite repair[21]. The glucose analog 1,5-anhydroglucitol (1,5AG), which is normally present in blood, can be phosphorylated by side activities of glucose-phosphorylating enzymes to form 1,5-anhydroglucitol-6-phosphate (1,5AG6P)[22]. G6PT transports 1,5AG6P into the ER lumen, where G6PC3 hydrolyzes it. When either G6PC3 or G6PT is deficient, 1,5AG6P accumulates and inhibits low-*K_M_* hexokinases, thereby impairing glucose phosphorylation and glycolysis. Its accumulation has been observed in patient granulocytes and in G6PC3-deficient neutrophil models, linking defective metabolite repair to impaired neutrophil function and survival[22, 23]. These findings reveal distinct phenotypes between G6PC3 deficiency and G6PC1 deficiency: whereas loss of G6PC1 primarily disrupts systemic glucose homeostasis, loss of G6PC3 particularly affects neutrophil homeostasis[8, 14, 24].

G6PC3 and G6PC1 also differ in substrate preference[25]. Although they are homologous proteins with conserved catalytic residues, biochemical studies have shown that G6PC3 hydrolyzes a broader range of phosphate-containing substrates than G6PC1[22, 25, 26]. In assays of recombinant human proteins, G6PC3 hydrolyzed 1,5AG6P and ribose-5-phosphate more efficiently than G6P, whereas G6PC1 favored G6P among the substrates examined[22]. The structural determinants underlying these differences in substrate recognition remain unclear.

Recent cryo-electron microscopy (cryo-EM) studies of human G6PC1 have provided insights into its architecture, substrate recognition, and catalytic mechanism[27, 28]. These structures offer a framework for investigating the G6Pase family, but they do not establish how G6PC3 recognizes its distinct substrates or how disease-associated variants affect its structure and function. Direct structural characterization of G6PC3 is therefore needed to address these questions.

Obtaining suitable G6PC3 samples for structural studies remains challenging. In our initial expression and purification experiments, human G6PC3 showed poor biochemical behavior, including aggregation under some detergent conditions and evidence of fusion-tag cleavage. In addition, the relatively small size of G6PC3 and its limited mass outside the membrane may complicate particle alignment and three-dimensional reconstruction by single-particle cryo-EM.

In this study, we screened G6PC3 orthologs by transient transfection and identified G6PC3 from the green sea turtle, Chelonia mydas (ChmG6PC3), as a promising candidate for structural studies. ChmG6PC3 was subsequently expressed at larger scale using the pEG-BacMam system and purified in lauryl maltose neopentyl glycol (LMNG) and cholesteryl hemisuccinate (CHS). Size-exclusion chromatography and preliminary cryo-EM two-dimensional (2D) classification were used to assess sample quality and oligomeric state. To introduce an additional feature for particle analysis, we fused an ALFA tag to the C terminus of ChmG6PC3 and examined its binding to an anti-ALFA nanobody (NbALFA) by cryo-EM 2D classification[29]. Together, these experiments establish a sample-preparation strategy for further structural investigation of G6PC3.

## 2. Materials and methods

### 2.1. Construct design

Codon-optimized sequences encoding human G6PC3 (HsG6PC3, NP_612396.1) and G6PC3 orthologs from Falco cherrug (FcG6PC3, XP_027661599.1), Callorhinchus milii (CmG6PC3, XP_007899617.2), Sorex araneus (SaG6PC3, XP_004621048.1), and Chelonia mydas (ChmG6PC3, XP_007061962.2) were synthesized by GenScript and cloned into the pEGFP-N1 vector with an N-terminal FLAG tag (DYKDDDDK).

For large-scale expression, ChmG6PC3 and ChmG6PC3-ALFA were cloned into a modified pEG-BacMam vector with an N-terminal FLAG tag, and a human rhinovirus 3C (HRV-3C) protease cleavage site followed by an enhanced green fluorescent protein (EGFP) tag at the C terminus. The ChmG6PC3-ALFA construct contained a C-terminal ALFA tag (PSRLEEELRRRLTEP) inserted between ChmG6PC3 and HRV-3C sequences.

The coding sequence for the anti-ALFA nanobody (NbALFA), containing an N-terminal PelB signal peptide and a C-terminal His tag, was synthesized and cloned into the pET-22b vector (Novagen). All constructs were verified by Sanger sequencing.

### 2.2. Small-scale expression by transient transfection

Small-scale expression was performed in Expi293F suspension cells (Thermo Fisher Scientific). Cells were maintained in Union-293 medium (Sino Biological) at 37 °C under 8% CO□, with orbital shaking at 125 rpm. At a cell density of 2.5 × 10□cells/mL, cells were transfected with linear polyethylenimine (PEI; molecular weight, 25 kDa; Polysciences) at a DNA: PEI mass ratio of 1:3, using 1.0 μg plasmid DNA per mL of culture. Cells were harvested 48 h after transfection, washed with cold phosphate-buffered saline (PBS), and stored at −80 °C until use.

### 2.3. Large-scale expression of ChmG6PC3 and ChmG6PC3-ALFA

Recombinant baculoviruses were generated in Spodoptera frugiperda Sf9 cells as described previously[30]. Briefly, Sf9 cells cultured in Sf-900 II SFM medium were transfected with recombinant bacmids using Cellfectin II. P1 viral stocks were harvested and used to infect suspension Sf9 cells to generate amplified P2 and P3 stocks.

For large-scale expression, HEK293S GnTI⁻ cells were cultured in suspension in FreeStyle 293 Expression Medium supplemented with 2% (v/v) fetal bovine serum at 37 °C under 8% CO□. At a cell density of 2.0–2.5 × 10□ cells/mL, cells were transduced with P2 or P3 baculovirus at a virus-to-culture ratio of approximately 1:50 (v/v). At 8–12 h post-transduction, sodium butyrate was added to a final concentration of 10 mM, and the culture temperature was reduced to 30 °C. Cells were harvested 48 h post-transduction by centrifugation at 4,000 × g for 15 min at 4 °C, flash-frozen in liquid nitrogen, and stored at −80 °C.

### 2.4. Purification of ChmG6PC3 and ChmG6PC3-ALFA

#### 2.4.1 Membrane protein extraction

Cell pellets from 1 L of culture were resuspended in 40 mL of lysis buffer comprising 20 mM HEPES (pH 7.5), 150 mM NaCl, 10% (v/v) glycerol, 1 mM phenylmethylsulfonyl fluoride (PMSF), and 1× EDTA-free protease inhibitor cocktail (Roche). Cells were disrupted using a Dounce homogenizer on ice. Membrane fractions were isolated by ultracentrifugation at 100,000×g (Beckman Type 45 Ti rotor) for 1 h at 4 °C. The crude membranes were resuspended in solubilization buffer containing 20 mM HEPES (pH 7.5), 150 mM NaCl, 10% (v/v) glycerol, 1% (w/v) lauryl maltose neopentyl glycol (LMNG, Anatrace), 0.2% (w/v) cholesteryl hemisuccinate (CHS, Anatrace), and protease inhibitor cocktail. The suspension was gently rotated for 2 h at 4 °C. Insoluble debris was removed by centrifugation at 100,000×g for 45 min at 4 °C.

#### 2.4.2. Affinity and size-exclusion chromatography (SEC)

The clarified supernatant was incubated with pre-equilibrated anti-DYKDDDDK G1 affinity resin (GenScript) for 2 h at 4 °C with gentle rotation. The resin was transferred to a gravity-flow column and washed with 20 column volumes of buffer containing 20 mM HEPES (pH 7.5), 150 mM NaCl, 0.02% (w/v) CHS, and either 0.1% (w/v) LMNG.

The resin-bound protein was cleaved on-column with recombinant HRV-3C protease at a protease-to-protein ratio of 1:20 (w/w) overnight at 4 °C to remove the C-terminal EGFP tag. The FLAG-tagged protein was then eluted with buffer containing 20 mM HEPES (pH 7.5), 150 mM NaCl, 0.002% (w/v) CHS, 0.01% (w/v) LMNG or GDN, and 200 μg/mL 3× FLAG peptide.

The eluate was concentrated using a 100 kDa molecular weight cut-off Amicon Ultra concentrator (Millipore) and applied to a Superose 6 Increase 10/300 GL column (Cytiva) equilibrated with 20 mM HEPES (pH 7.5), 150 mM NaCl, 0.001% (w/v) CHS, and 0.005% (w/v) LMNG. Peak fractions were analyzed by SDS-PAGE and Coomassie Brilliant Blue staining. Selected fractions were pooled, concentrated, and stored at −80 °C until further analysis.

### 2.5. Expression and purification of NbALFA

NbALFA was expressed in Escherichia coli BL21 (DE3) cells. Bacterial cultures were grown in terrific broth containing 100 μg/mL ampicillin at 37 °C to an optical density at 600 nm (OD□□□) of 0.8. Expression was induced with 0.5 mM isopropyl-β-D-1-thiogalactopyranoside, and the cultures were incubated with shaking at 20 °C for 16 h. Cells were harvested, and the periplasmic fraction was extracted by osmotic shock. NbALFA was purified using Ni-NTA agarose (Qiagen). The resin was washed with buffer containing 20 mM HEPES (pH 7.5), 150 mM NaCl, and 30 mM imidazole, and the nanobody was eluted with buffer containing 20 mM HEPES (pH 7.5), 150 mM NaCl, and 300 mM imidazole. The eluate was further purified using a Superdex 75 Increase 10/300 GL column equilibrated with 20 mM HEPES (pH 7.5), 150mM NaCl. Selected peak fractions were pooled, concentrated, and stored at −80 °C until use.

### 2.6 Assembly of ChmG6PC3-ALFA and NbALFA complex

Purified ChmG6PC3-ALFA was incubated with NbALFA at a ChmG6PC3-ALFA: NbALFA molar ratio of 1:1.5 for 1 h at 4 °C. The mixture was applied to a Superdex 200 Increase 10/300 GL column equilibrated with SEC buffer containing 20mM HEPES (pH 7.5), 150mM NaCl, 0.001% CHS, and 0.005% LMNG to separate the complex from unbound nanobody. Fractions corresponding to the complex peak were pooled and concentrated to 2–3 mg/mL for cryo-EM grid preparation.

### 2.7. Cryo-EM grid preparation, data acquisition, and 2D classification

Aliquots of 3.5 μL of purified wild-type ChmG6PC3, or the ChmG6PC3-ALFA–NbALFA complex, at approximately 2.5 mg/mL, were applied to amorphous alloy grids (CryoMatrix Au300-R1.2/1.3; Zhenjiang Lehua Electronic Technology). Grids were glow-discharged at 15 W for 45 s before sample application. They were then blotted for 3.5 s at 4 °C and 100% relative humidity and plunge-frozen in liquid ethane using a Vitrobot Mark IV (Thermo Fisher Scientific).

Data were collected on a Titan Krios G3i transmission electron microscope (Thermo Fisher Scientific) operated at 300 kV and equipped with a Gatan K3 Summit direct electron detector. Images were acquired using SerialEM 4.1 at a nominal magnification of 105,000×, corresponding to a calibrated pixel size of 0.85 Å. The defocus range was −1.2 to −2.2 μm. Each movie was recorded in 50 frames over 2.0 s, with a total electron dose of approximately 52 e⁻/Å².

Movie frames were aligned, dose-weighted, and summed using MotionCor2 within RELION 4.0[31]. Contrast transfer function parameters were estimated using Patch CTF Estimation in cryoSPARC v4[32]. Particles were selected using blob-based and template-based picking, extracted with a box size of 256 pixels, and subjected to multiple rounds of reference-free 2D classification to assess particle features, oligomeric state, and nanobody-associated density.

## 3. Results

### 3.1. Ortholog screening identifies ChmG6PC3 as a candidate for structure studies

To identify a G6PC3 ortholog suitable for structural analysis, we compared the expression and purification behavior of vertebrate G6PC3 proteins on a small scale using transient transfection. This approach was motivated by the unfavorable biochemical behavior observed for human G6Pase constructs in our preliminary experiments (data not shown).

Sequence alignment revealed substantial conservation between ChmG6PC3 and human G6PC3 (HsG6PC3) in the catalytic motifs and regions corresponding to the annotated transmembrane segments (Fig. 1A). Human G6PC1 (HsG6PC1) shared conserved catalytic residues with the G6PC3 proteins, but its sequence differed outside these conserved regions. This divergence emphasizes the importance of investigating G6PC3 directly rather than relying solely on structural information from G6PC1.

**Figure 1.**
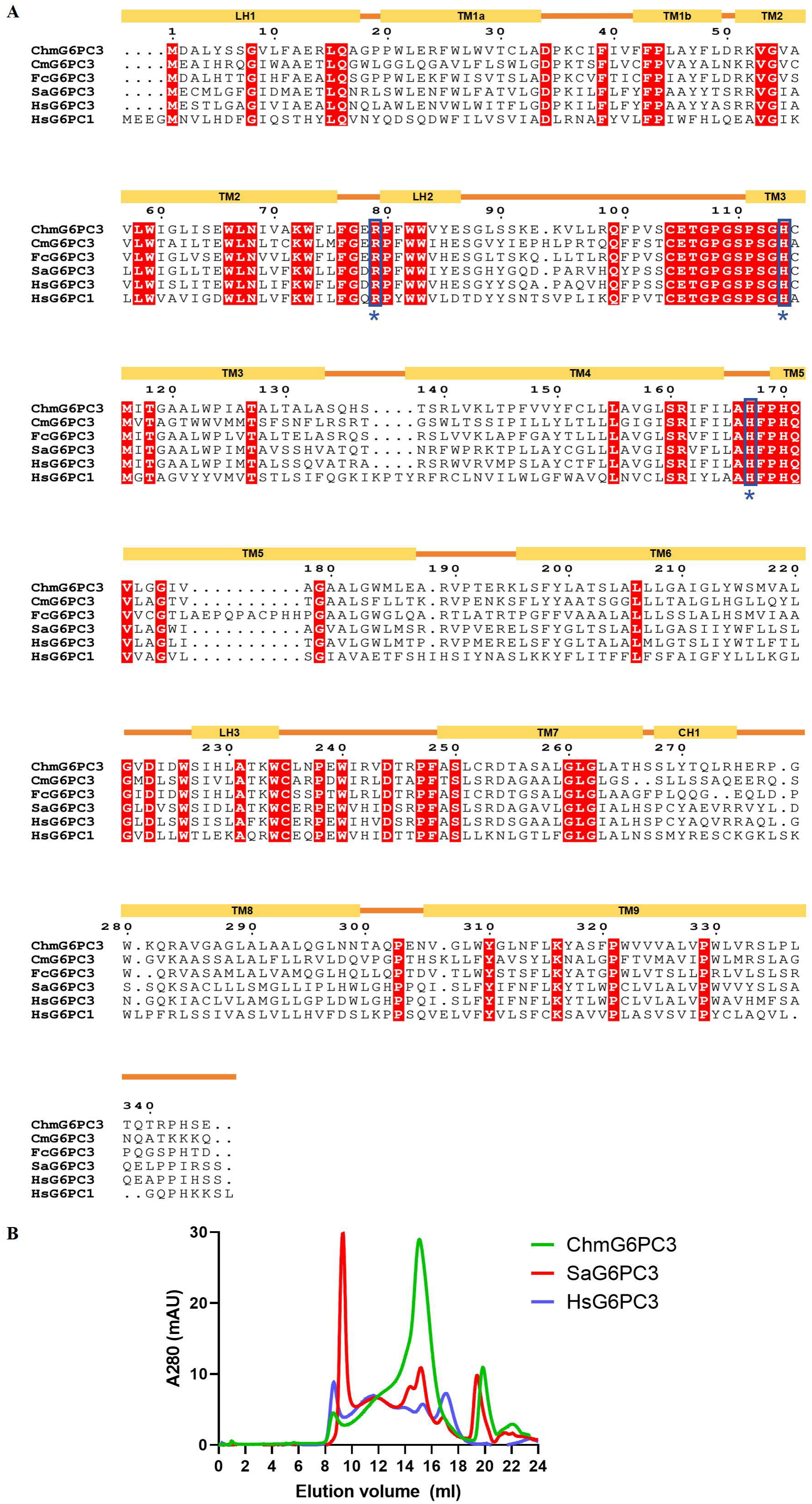
Sequence alignment and screening of G6PC3 orthologs. (A) Amino acid sequence alignment of G6PC3 from *Chelonia mydas* (ChmG6PC3), *Callorhinchus milii* (CmG6PC3), *Falco cherrug* (FcG6PC3), *Sorex araneus* (SaG6PC3), and human (HsG6PC3), with human G6PC1 (HsG6PC1). Annotated transmembrane segments and helices are indicated above the alignment. Blue asterisks indicate conserved catalytic residues. (B) Size-exclusion chromatography (SEC) profiles of ChmG6PC3, SaG6PC3, and HsG6PC3 following transient expression and affinity purification. Protein elution was monitored by absorbance at 280 nm.

For the expression screen, G6PC3 orthologs were transiently expressed in Expi293F cells. Recombinant proteins from 100 mL of culture per construct were solubilized in LMNG/CHS and subjected to anti-FLAG affinity purification followed by size-exclusion chromatography (SEC). Among all the tested orthologs, only ChmG6PC3 displayed a prominent SEC peak at approximately 15 mL. The corresponding peak was less prominent for either SaG6PC3 or HsG6PC3 under the tested conditions (Fig. 1B). ChmG6PC3’s favorable recovery, together with its sequence conservation with HsG6PC3, supported its selection for larger-scale production and cryo-EM evaluation.

### 3.2. Large-scale expression and purification of ChmG6PC3

To produce ChmG6PC3 for cryo-EM analysis, we expressed it in HEK293S GnTI⁻ cells using the pEG-BacMam system. The construct contained an N-terminal FLAG tag and a C-terminal EGFP tag, which were separated from ChmG6PC3 by an HRV-3C protease cleavage site (Fig. 2A). EGFP fluorescence allowed us to monitor expression before purification. Fluorescence microscopy revealed EGFP-positive cells following transduction, indicating successful expression of the recombinant construct (Fig. 2B).

**Figure 2.**
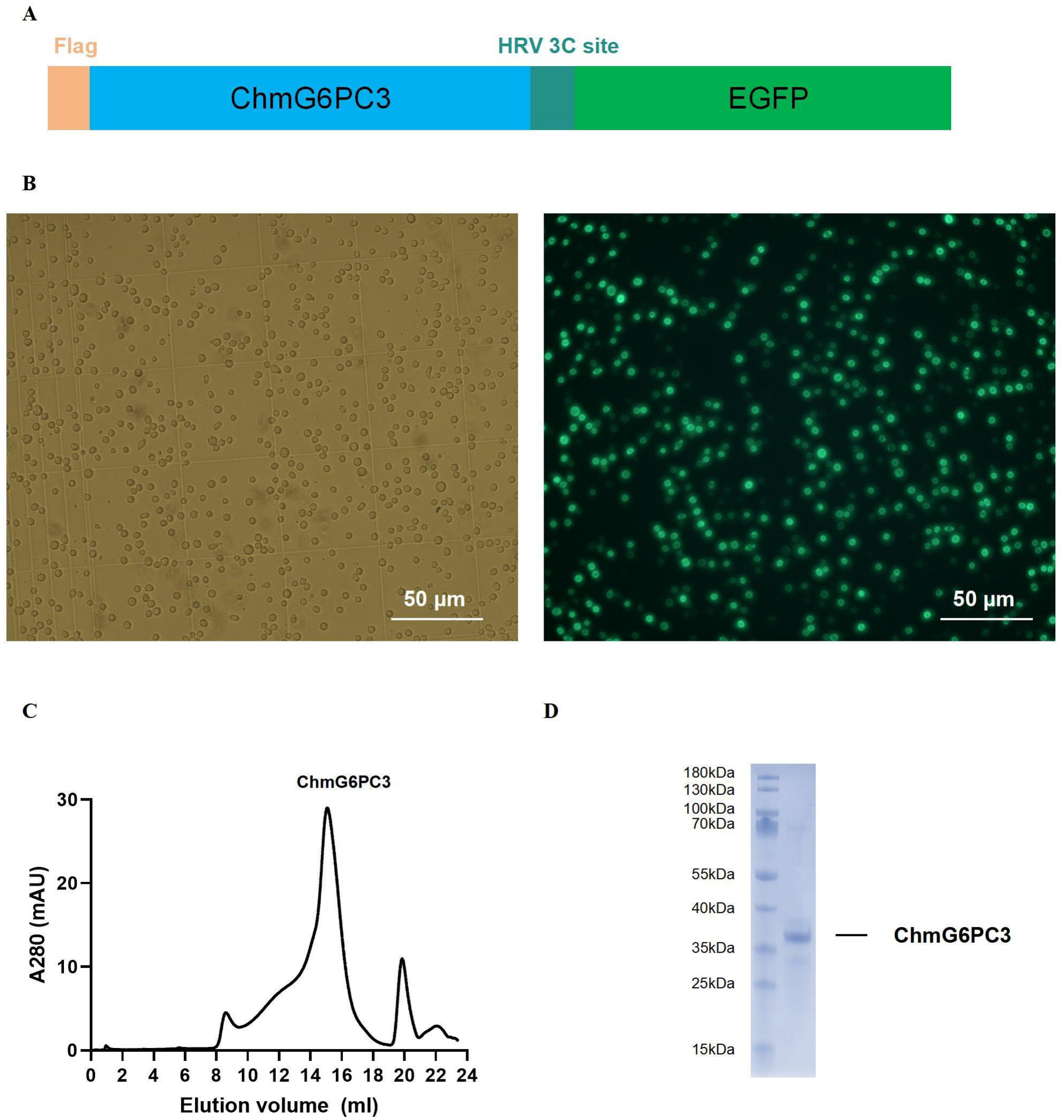
Expression and purification of ChmG6PC3. (A) Schematic of the ChmG6PC3 expression construct, showing the N-terminal FLAG tag, HRV-3C protease cleavage site, and C-terminal EGFP tag. (B) Representative bright-field (left) and EGFP fluorescence (right) images of cells expressing ChmG6PC3. Scale bars, 50 μm. (C) SEC profile of purified ChmG6PC3. Protein elution was monitored by absorbance at 280 nm. (D) Coomassie-stained SDS-PAGE analysis of the ChmG6PC3. The band corresponding to ChmG6PC3 is indicated.

We optimized expression conditions and selected a virus-to-culture ratio of approximately 1:50 and an expression temperature of 30 °C for subsequent production (optimization data not shown). Membranes from a one-liter culture were extracted with 1% LMNG and 0.2% CHS. ChmG6PC3 was then purified using anti-FLAG affinity chromatography, followed by size-exclusion chromatography (SEC) in a LMNG/CHS-containing buffer.

The SEC profile showed a prominent peak at approximately 15 mL, together with additional material eluting before and after the main peak (Fig. 2C). Analysis of the main-peak fraction by Coomassie-stained SDS-PAGE revealed a predominant band slightly above 35 kDa, which corresponds to the expected position of ChmG6PC3 (Fig. 2D). The presence of a major SEC peak and a predominant protein band supported the use of this fraction for preliminary cryo-EM analysis. Further characterization was then performed to assess the distribution of particles and the possible oligomeric organization of the purified protein.

### 3.3. Preliminary cryo-EM characterization of ChmG6PC3

Purified ChmG6PC3 was vitrified and examined by cryo-EM to assess particle distribution and obtain preliminary information about its oligomeric state. A representative micrograph showed particles distributed across the imaged area (Fig. 3A). A dataset of 2,538 movies was processed, and 1,105,556 particles were subjected to reference-free two-dimensional (2D) classification.

**Figure 3.**
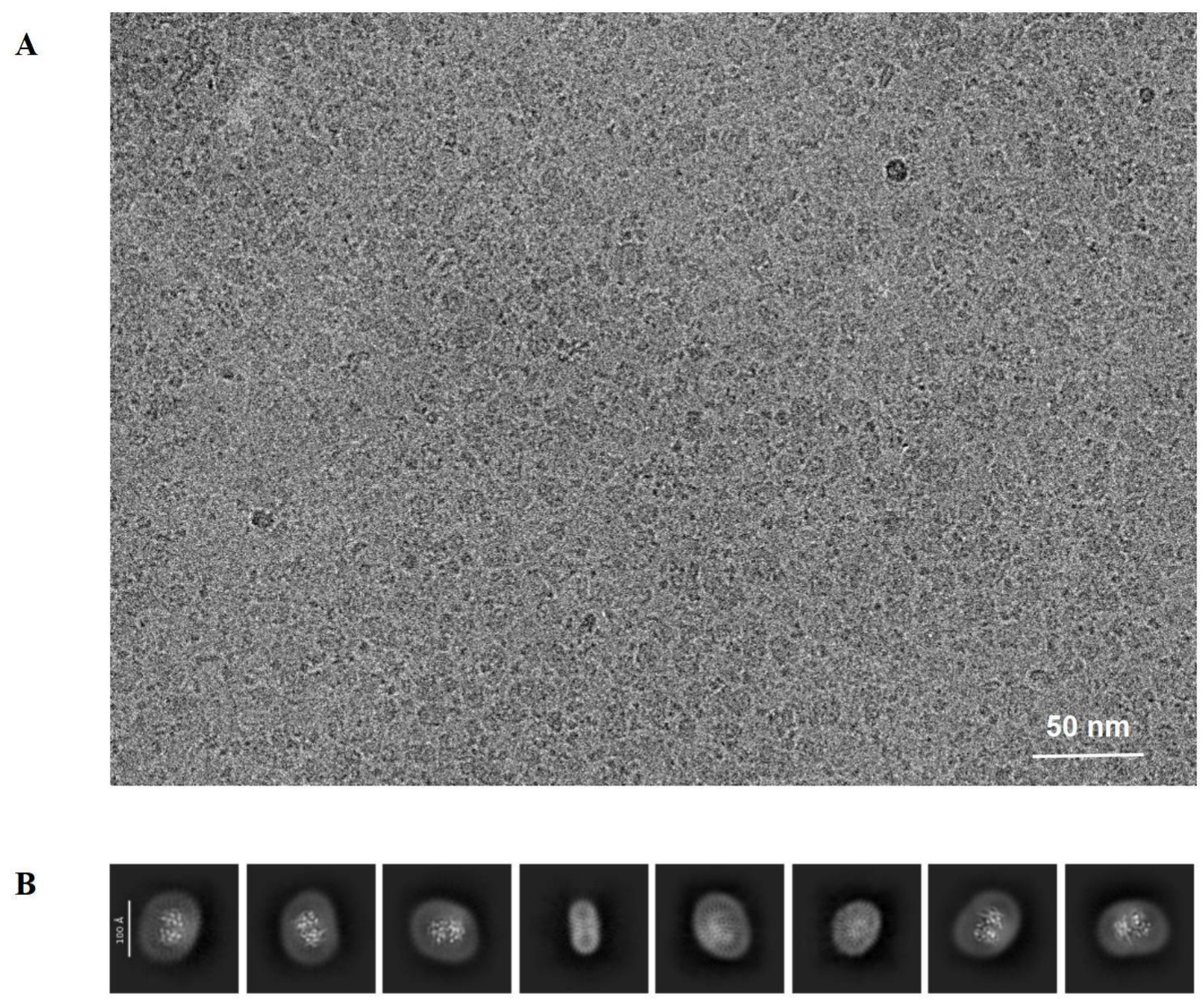
Preliminary cryo-EM characterization of ChmG6PC3. (A) Representative cryo-EM micrograph of purified ChmG6PC3. Scale bar, 50 nm. (B) Representative 2D class averages. The averages include views with features consistent with a dimeric assembly. Scale bar, 100 Å.

The resulting class averages revealed recognizable particle features. Notably, the top-view classes exhibited protein densities that were consistent with a dimeric ChmG6PC3 assembly (Fig. 3B). These observations support the presence of a dimer-like population in the detergent solutions. Further characterization is needed to validate the oligomer and determine its physiological relevance.

While the class averages provided preliminary insights into particle organization, the limited features outside the detergent micelle complicated the distinction between the N- and C-terminal sides of the particles. We therefore explored a construct-engineering strategy to introduce an additional feature for subsequent particle analysis.

### 3.4. Engineering and purification of the ChmG6PC3-ALFA-NbALFA complex

To add an extra fiducial feature without altering the conserved catalytic regions, we employed the ALFA-tagging strategy. The short ALFA peptide is recognized by a high-affinity anti-ALFA nanobody (NbALFA), which contributes additional mass for cryo-EM particle analysis[29]. We placed the ALFA tag at the C terminus of ChmG6PC3, which is predicted to face the cytoplasmic side of the ER membrane [33]. This design makes the tag accessible to the nanobody while minimizing interference with the luminal catalytic region [26].

The resulting construct, ChmG6PC3-ALFA, contains an N-terminal FLAG tag and a cleavable C-terminal EGFP tag (Fig. 4A). EGFP fluorescence was observed in transduced cells, supporting expression of the engineered construct (Fig. 4B). Following purification in LMNG/CHS, ChmG6PC3-ALFA was mixed with NbALFA that was purified separately and then subjected to SEC again. The chromatogram showed a prominent peak at approximately 13 mL, alongside free excess NbALFA (Fig. 4C). SDS-PAGE analysis of the selected peak fraction revealed a predominant band corresponding to ChmG6PC3 and a lower-molecular-weight band corresponding to NbALFA (Fig. 4D). These results are consistent with the recovery of ChmG6PC3-ALFA together with the NbALFA, which upports further evaluation of the sample by cryo-EM.

**Figure 4.**
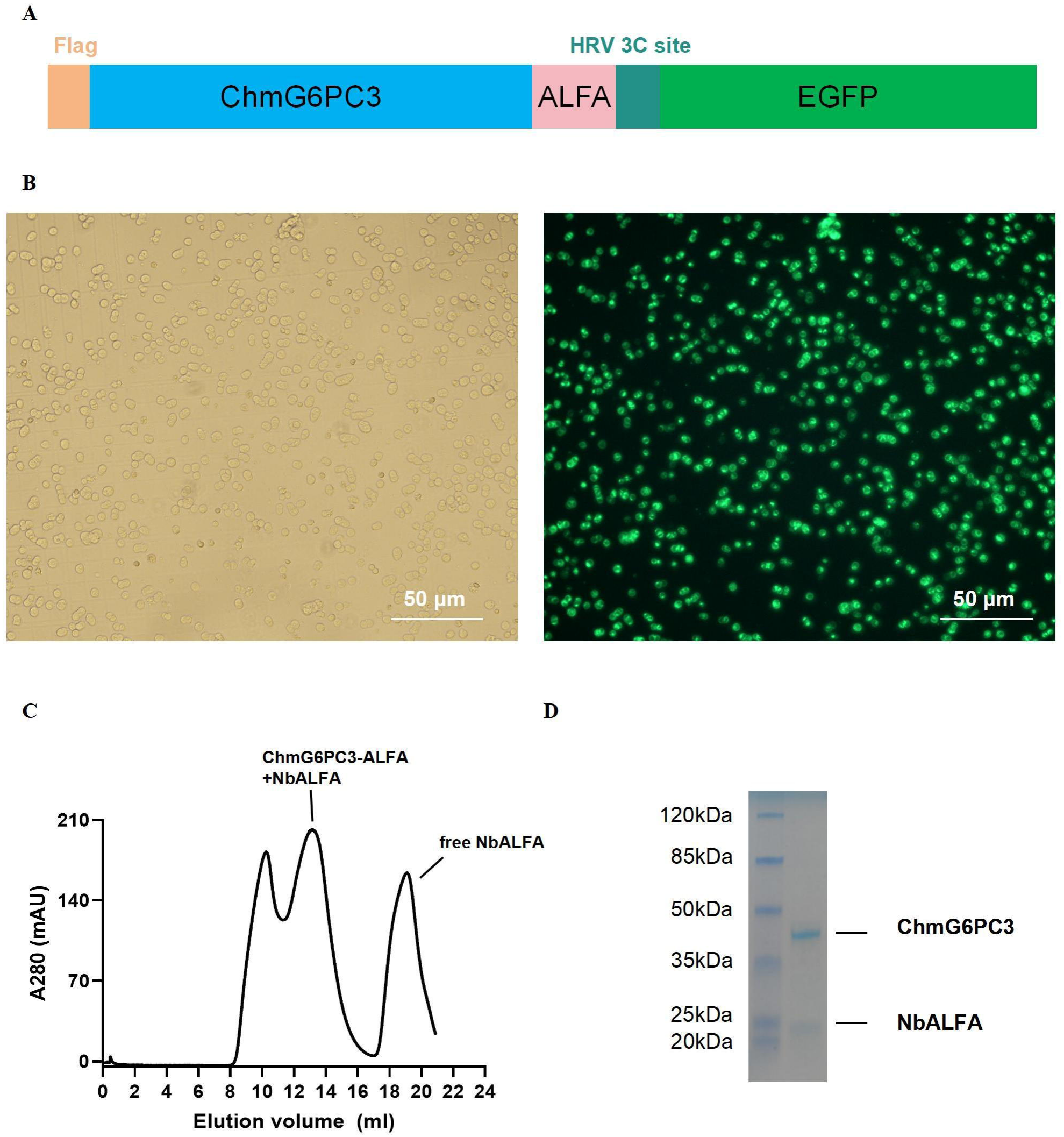
Expression and purification of the ChmG6PC3-ALFA–NbALFA sample. (A) Schematic of the ChmG6PC3-ALFA expression construct, showing the N-terminal FLAG tag, C-terminal ALFA tag, HRV-3C cleavage site, and EGFP tag. (B) Representative bright-field (left) and EGFP fluorescence (right) images of cells expressing ChmG6PC3-ALFA. Scale bars, 50 μm. (C) SEC profile ChmG6PC3-ALFA-NbALFA complex. The peak corresponding to the complex and the peak corresponding to excess free NbALFA are indicated. (D) Coomassie-stained SDS-PAGE analysis of the complex peak fraction. Bands corresponding to ChmG6PC3-ALFA and NbALFA are indicated.

### 3.5. Preliminary cryo-EM characterization of ChmG6PC3-ALFA-NbALFA complex

The ChmG6PC3-ALFA–NbALFA sample was vitrified and examined by cryo-EM (Fig. 5A). A total of 2,158 movies were collected, and 1,192,973 particles were subjected to reference-free 2D classification. The resulting averages included side views with additional densities adjacent to the main protein-associated density. This is consistent with binding of NbALFA to the C-terminal ALFA tag (Fig. 5B).

**Figure 5.**
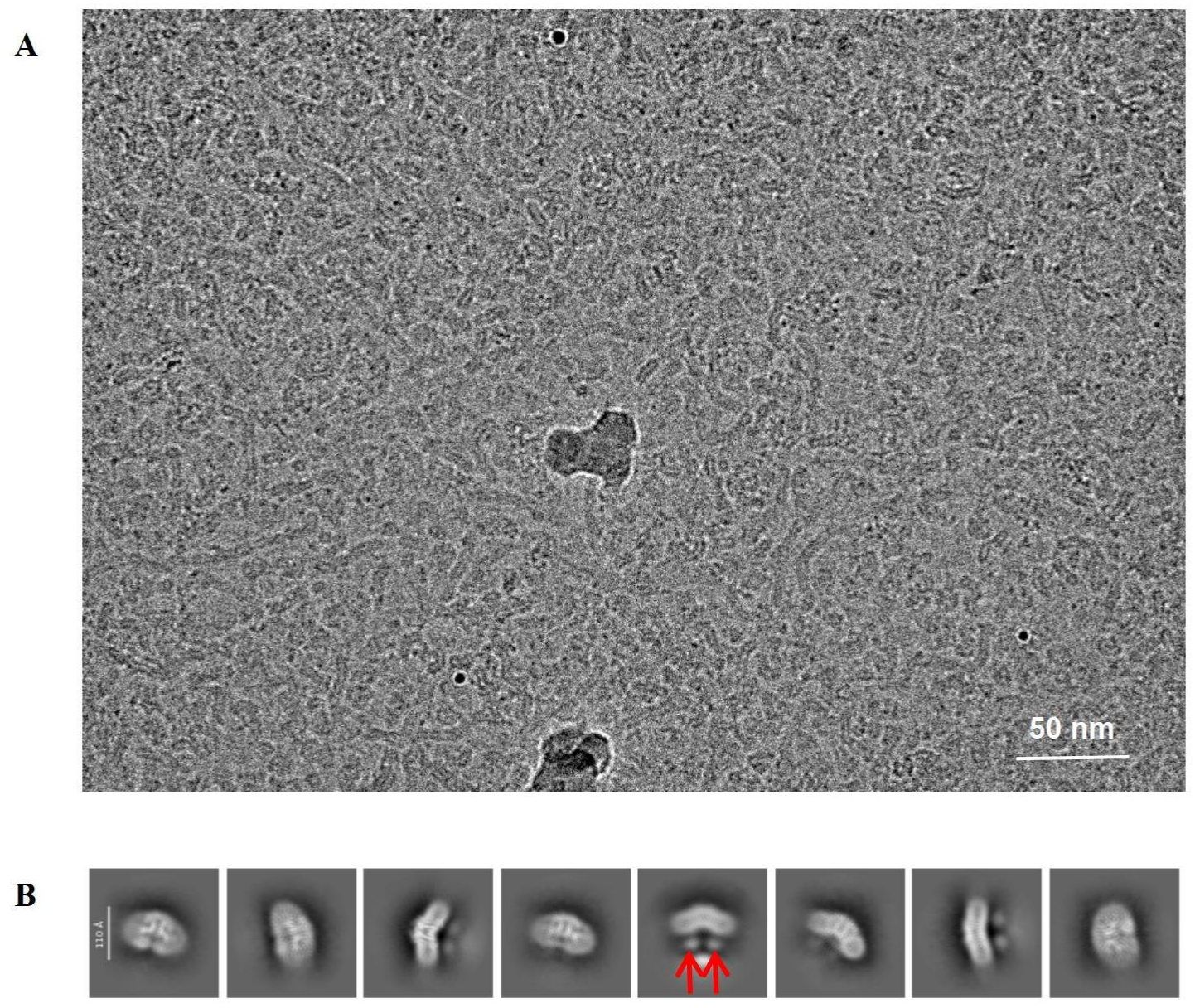
Preliminary cryo-EM characterization of the ChmG6PC3-ALFA–NbALFA complex. (A) Representative cryo-EM micrograph of the complex sample. Scale bar, 50 nm. (B) Representative 2D class averages. Red arrows indicate additional densities corresponding to bound NbALFA. Scale bar, 100 Å.

The nanobody-associated density allowed us to distinguish the C-terminal side from the N-terminal side of the complex. Compared with the wildtype ChmG6PC3 dataset, however, fewer top-view classes were obtained, indicating a preferred orientation in the complex dataset. Despite multiple rounds of 2D classification, the data could not be advanced to 3D reconstruction.

Together, these results suggest that NbALFA binding offers an additional feature for interpreting ChmG6PC3 particle views. Further optimization of the sample and grid conditions is needed to improve the distribution of orientations and enable 3D structural analysis.

## 4. Discussion

G6PC3 contributes to neutrophil function and survival by working with G6PT to eliminate the inhibitory metabolite 1,5-anhydroglucitol-6-phosphate (1,5AG6P)[18, 22]. Understanding how G6PC3 recognizes this substrate and how disease-associated variants affect its function requires structural information. Here, ortholog screening was used as an alternative to the unfavorable purification behavior observed for HsG6PC3. ChmG6PC3 exhibited favorable recovery and produced well-dispersed particles following BacMam expression and purification in LMNG/CHS. Its sequence conservation with human G6PC3 supports its use as a structural candidate, however, comparative functional studies are needed to determine the extent to which the two enzymes resemble one another.

The dimer-like ChmG6PC3 particles are of particular interest because the available HsG6PC1 cryo-EM structures were reconstructed as monomers[27, 28]. Top-view classes of ChmG6PC3 and side-view classes of the nanobody-bound sample both support a dimeric interpretation. However, this discrepancy involves different proteins from different species, and the ChmG6PC3 assignment is based on 2D class averages of detergent-purified protein. Further biochemical characterization, including analysis in membrane-like environments and comparison with HsG6PC3, is needed to determine whether dimerization is conserved and physiologically relevant.

Despite the favorable dispersion of the particles, the limited features outside the detergent micelle made it difficult to distinguish the N- and C-terminal sides of ChmG6PC3, which prevented progression to 3D reconstruction. To address this limitation, we introduced a C-terminal ALFA tag as a binding site for NbALFA. We positioned the tag away from the predicted luminal catalytic region to minimize potential interference with the catalytic core [26, 33]. In the complex dataset, nanobody-associated density provided a feature that distinguished the two sides of the particle. Side-view classes showed clearer features attributable to the transmembrane region. These observations support the value of the tagging strategy for interpreting particle views.

In summary, ortholog screening, BacMam expression, and LMNG/CHS purification provide ChmG6PC3 suitable for cryo-EM analysis. The dimer-like particles raise questions about the oligomeric state of G6PC3 that warrant independent biochemical and functional investigations. The C-terminal ALFA construct offers a starting point for testing whether nanobody binding can facilitate subsequent structural determination.

## CRediT authorship contribution statement

Conceptualization, Methodology, Supervision, Writing – review & editing, Funding acquisition: Hongli Hu & Xue Guo.

Investigation, Validation, Writing – original draft: Geshu Zhang & Wanqin Zhang.

## Acknowledgements

This work was supported by the National Natural Science Foundation of China (project no. 32401019 to X.G.), Shenzhen Science and Technology Innovation Committee (project no. JCYJ20230807114207016 to X.G., JCYJ20240813113600001 to H.H.), Guangdong Provincial Department of Science and Technology (project no. 2024TQ08A721 to H.H.), and the Kobilka Institute of Innovative Drug Discovery at the Chinese University of Hong Kong, Shenzhen (to X.G. and H.H.). We thank the staff of the Kobilka Cryo-EM Center at The Chinese University of Hong Kong, Shenzhen, for technical support with grid screening and data collection.

## Declaration of generative AI and AI-assisted technologies in the manuscript preparation process

Statement: During the preparation of this work the authors used DeepL Write and Gemini to improve the language and clarity of the text. After using this tool/service, the authors reviewed and edited the content as needed and take full responsibility for the content of the published article.

